# A quantitative structure-activity relationship tool to consider biliary excretion and enterohepatic circulation of glucuronides in physiologically based kinetic modeling

**DOI:** 10.64898/2026.12.21.775800

**Authors:** Hélène Bigonne, Angelina Romanov, Adrien Moulart, Shana J. Sturla, Georg Aichinger

## Abstract

1.

Enterohepatic circulation (EHC) can substantially alter biokinetics of chemicals, particularly those undergoing hepatic glucuronidation. This should be considered to accurately predict internal exposures with physiologically based kinetic (PBK) modeling and therefore to reduce uncertainty in animal-free next generation risk assessment (NGRA). However, integrating biliary clearance into such models remains hampered by its limited predictability and a lack of animal-free approaches for its quantification. Here, we tackled this gap with quantitative structure-activity relationship (QSAR) models predicting glucuronide substrate status and intrinsic clearance through the hepatobiliary transporter multidrug resistance-associated protein 2 (MRP2). By systematic literature appraisal of transport assays, we curated a database of 41 glucuronides as a training set. Six models derived from several descriptor selection and modeling approaches were created. Those were evaluated in terms of predictive performance and generalizability against an independent application set built from 13 PBK models identified from literature, spanning 27 glucuronide metabolites of environmental contaminants, mycotoxins, phytoestrogens, or pharmaceuticals. This structure-based parameterization of EHC was applicable to 90% of monoglucuronides of the application set, and its integration in the original PBK models yielded predictions within 2-fold of experimental in vivo values for 73% of the comparisons. These results demonstrate that structure-based parameterization of glucuronide EHC in PBK models is achievable without further reliance on empirical calibration, enabling mechanistically grounded prediction of the biokinetics of chemicals that undergo glucuronidation and subsequent EHC.

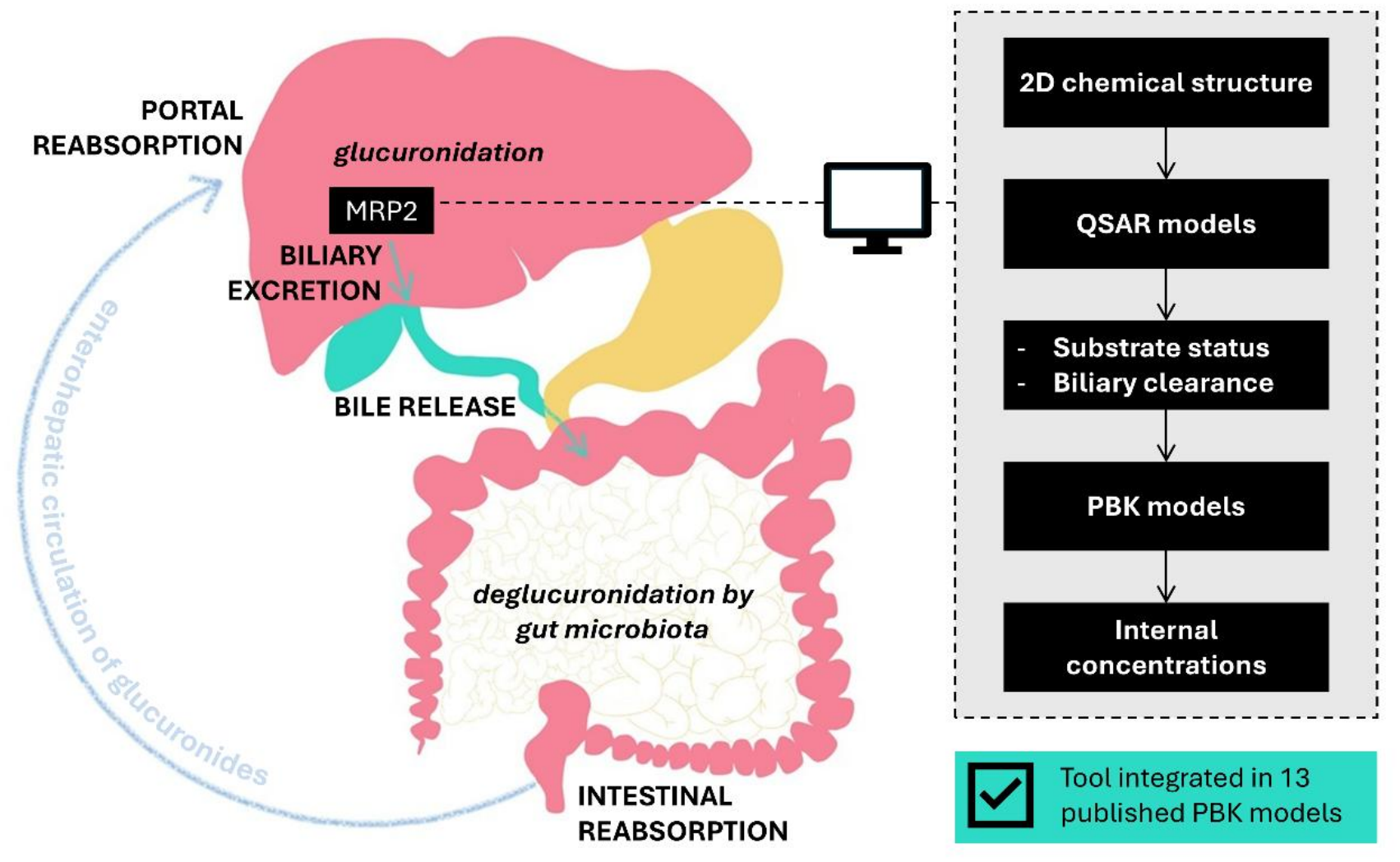

## 2. Introduction

Enterohepatic circulation (EHC) is a physiological process enabling the recycling of bile acids and enzymatically conjugated steroid hormones, allowing their reuse and delaying overall elimination. Upon excretion from the liver into the bile, hepatic conjugates such as glucuronides and sulfates reach the intestine, where the gut microbiome can efficiently deconjugate them before they re-enter systemic circulation (Roberts et al., 2002). This mechanism works also for drugs and environmental xenobiotics that undergo phase II hepatic biotransformation, increasing half-life and generating a secondary peak in blood concentration profiles. By restoring aglycone bioactivity and prolonging systemic exposure (Drevland et al., 2025), EHC amplifies the accumulation potential of toxic chemicals, with direct implications for chemical risk assessment (Cao et al., 2022). Given these consequences for internal exposure dynamics, predictive toxicokinetics in risk assessment should explicitly account for EHC.

Current representations of EHC in physiologically based kinetic (PBK) models do not meet next-generation risk assessment (NGRA) requirements, since they heavily rely on in vivo data for parameter fitting (Paini et al., 2019). Since human kinetic data is available only for a fraction of chemicals, rodent data is used extensively (Bigonne et al., 2025; Sharma et al., 2023). This approach directly contradicts the objective of replacing animal testing and moreover might yield inadequate accuracy for human risk assessment due to extensive interspecies differences in EHC (Grime & Paine, 2013; Klaassen & Watkins, 1984; Lai, 2009). Beyond data availability, parameter fitting carries an inherent risk of overfitting to the measured population, and requires independent datasets for model evaluation on which the model must be completely naïve (Loizou et al., 2008). Using the sparse kinetic data available for parameterisation therefore reduces the data available for robust model evaluation. Moreover, the gut microbiome is increasingly recognized to play a pivotal role in chemical biotransformation, often resulting in the formation of unique, bioactivated metabolites (Koppel et al., 2017). Microbiome-compentent PBK modeling has been suggested as a means of quantitatively characterizing the potential health effects of such biotransformations (Stevanoska et al., 2024), but rely on the accurate prediction of intestinal concentrations of the substrate. For these reasons, a human physiology-based, mechanistic approach to parameterize EHC in PBK modeling is critically needed for reliable chemical risk assessment. Biliary excretion involves the transfer of chemicals from hepatocytes to the bile canaliculi across the apical membrane, which harbours ATP-dependent efflux transporters with varying substrate specificities (Roberts et al., 2002). Quantifying this transfer requires direct bile sampling, an invasive procedure restricted to patients with severe underlying conditions and therefore poorly representative of the general population (Ghibellini et al., 2006). A capacity to predict biliary excretion would thus represent a valuable step forward in EHC parameterisation. Biliary excretion rates depend on chemical structure, as canalicular efflux transporters exhibit selective affinity for certain chemicals. Previous predictive efforts have begun to explore this structure-excretion relationship, converging on two key insights: structural determinants of biliary excretion are chemical-type-specific, and biliary clearance reflects the substrate specificity of distinct efflux transporters. Glucuronide conjugates structurally align with these features but have not yet been included in such predictive analyses.

Glucuronides are anionic species within the hepatocyte compartment. Their limited lipophilicity precludes passive diffusion across the apical membrane, making active transport the obligatory route for biliary excretion (Yang et al., 2017). The most abundant hepatic efflux transporter specialised in organic anions export is MRP2 (Jemnitz et al., 2010). Multiple in vitro transport studies have revealed that MRP2 substrate status and intrinsic clearance vary considerably within the glucuronide class, reflecting fine structural modulation of clearance even within this single chemical class. MRP2 affinity has already been used as a mechanistic proxy for EHC parameterisation in a PBK model for cabozantinib. This application was to a cationic parent chemical rather than an anionic glucuronide conjugate, with the affinity value remaining dependent on kinetic data fitting (Gerner & Scherf-Clavel, 2021). MRP2-mediated intrinsic clearance of glucuronide conjugates is similarly expected to inform EHC parameterisation in PBK models.

No approach exists currently to predict MRP2-mediated glucuronide clearance on the basis of chemical structure. Thus, we curated published experimental data on glucuronide transport through MRP2, and developed QSAR models predicting MRP2-mediated biliary transport from chemical structure alone. In a first stage, glucuronides were classified as MRP2 substrates or non-substrates, and in a second stage, biliary clearance rates were predicted for substrates. The predictions were used to parameterize EHC in a set of previously published human PBK models spanning structurally diverse chemicals, enabling the evaluation of structure-based EHC parameterization against observed kinetic data. The results suggest that predicting glucuronide transport through MRP2 is a suitable basis for EHC parameterisation in PBK models and that it can be performed with a freely available and reliable tool aligned with NGRA requirements.

## 3. Methods

### 3.1. Dataset of glucuronide MRP2-mediated transport

A literature search using the terms “MRP2” and “glucuronide” was performed on PubMed in October 2023 (358 records), screened as adapted from the PRISMA 2020 statement (Page et al., 2021; **Figure S1**), and returned the following articles: Adachi et al., 2005; Ahmed et al., 2008; Akao et al., 2007; Brand et al., 2011; Chu et al., 1997; Chu et al., 2004; Chu et al., 1998; Chu et al., 2009; Daidoji et al., 2003; Dietrich et al., 2001; Fahrmayr et al., 2012; Ge et al., 2016; Gerk et al., 2007; Gilibili et al., 2017; Gopaul et al., 2021; Guo et al., 2022; Hagenauer et al., 2004; Hu et al., 1994; Jäger et al., 2003; Järvinen et al., 2018; Järvinen et al., 2020; Järvinen et al., 2019; Järvinen et al., 2017; Jedlitschky et al., 1997; Jiang et al., 2017; Kamisako et al., 1999; Kato et al., 2012; Keemink et al., 2018; Kim et al., 2003; Kimoto et al., 2015; Kogame et al., 2019; Kong et al., 2016; Kosaka et al., 2011; Kouzuki et al., 2000; Kuipers et al., 1989; Lecureux et al., 2009; Leslie et al., 2001; Li et al., 2012; C. Y. Li et al., 2019; Y. Li et al., 2019; Liu et al., 2012; Maier-Salamon et al., 2009; Makino et al., 2008; Martha et al., 2023; Megaraj et al., 2011; Miranda et al., 2008; Mizuno et al., 2007; Moriwaki et al., 2004; Niinuma et al., 1997; Nomura et al., 2008; O’Leary et al., 2003; Patel et al., 2013; Patel et al., 2019; Ridhi & Reza, 2011; Sakamoto et al., 2008; Seitz et al., 1998; Takada et al., 2004; Thormann et al., 2015; Trdan Lušin et al., 2012; Uoti et al., 2025; van de Wetering et al., 2007; Walle et al., 1999; M. Wang et al., 2015; Wang et al., 2016; Wang et al., 2018; Wright & Dickinson, 2004; Xiaocui et al., 2020; Xiong et al., 2000; Xu et al., 2009; Zamek-Gliszczynski et al., 2013; Zamek-Gliszczynski et al., 2006; Zheng et al., 2016.

The final dataset consisted of 41 unique glucuronidated chemicals, for which MRP2 substrate status had been mechanistically evaluated using either vesicular transport assays (inside-out or canalicular membrane vesicles) or directional apical transport assays in MRP2-transfected polarized cell monolayers (**Table S1**; (Chu et al., 2004; Chu et al., 1998; Chu et al., 2009; Fahrmayr et al., 2012; Gopaul et al., 2021; Guo et al., 2022; Järvinen et al., 2018; Järvinen et al., 2020; Järvinen et al., 2019; Järvinen et al., 2017; Jedlitschky et al., 1997; Kimoto et al., 2015; Kogame et al., 2019; Leslie et al., 2001; C. Y. Li et al., 2019; Megaraj et al., 2011; Mizuno et al., 2007; Patel et al., 2013; Patel et al., 2019; Takada et al., 2004; Uoti et al., 2025; van de Wetering et al., 2007; M. Wang et al., 2015; Wang et al., 2018). Inclusion required demonstration of ATP-dependent transport and confirmed chemical identity of the glucuronide, including known glucuronidation position. Chemicals were classified as “substrates” if statistically significant ATP-dependent transport was demonstrated relative to control vesicles, or if saturable kinetics (Km, Vmax) were reported. “Non-substrates” were those for which ATP-dependent transport was undetectable, non-significant, or negligible (<1% of E217G (estradiol 17β-D-glucuronide) transport rate in the same preparation). “Dataset 1” comprised 30 substrates and 11 non-substrates. Dataset 2 was a subset restricted to substrates with saturable kinetics quantified in inside-out Sf9 (insect cell-derived) vesicles and sufficient information for in vivo scaling, comprising 18 glucuronides. For each glucuronide in dataset 2, in vitro intrinsic clearance was calculated as Cl_int_ (µL/min/mg protein, calculation in **Table S1**).

### 3.2. Descriptor calculation and selection

Molecular descriptors were computed from SMILES strings using freely accessible methods. Two descriptor selection strategies were compared: MSD (manually selected descriptors) and GASD (genetic algorithm-selected descriptors). The MSD strategy relied on a fixed, manually curated descriptor set commonly used as PBPK input parameters (logP, logD, molecular weight (MW), number of H-bond donors (HBD), topological polar surface area (TPSA), total bond count (n_bonds)), calculated with RDKit (version 2025.09.6). The GASD strategy started from a larger feature pool, comprising all 2D descriptors from RDKit and Mordred (version 1.2.0). (Moriwaki et al., 2018) This pool was filtered by removing descriptors with more than 20% missing values, near-zero variance (threshold = 0.01), and pairwise Pearson correlation above 0.85. A genetic algorithm (DEAP version 1.4.4, (Fortin et al., 2012)) then selected descriptors from the filtered pool, run with a population of 100 individuals over 150 generations. The maximum number of descriptors was capped a priori rather than determined by the algorithm, at four for Dataset 1 and two for Dataset 2, keeping roughly ten compounds per descriptor to limit overfitting.

### 3.3. QSAR model development

Two modeling objectives were pursued: (i) classification of glucuronide substrate status toward MRP2, and (ii) prediction of Cl_int_. All models were implemented using scikit-learn version 1.7.2. (Pedregosa et al., 2011) For objective (i), a classification step was applied to Dataset 1, yielding **Model A**. For objective (ii), Dataset 2 fed two parallel approaches: a regression step predicting Cl_int_ directly (**Model B**) and a classification step assigning glucuronides to low or high clearance classes based on a threshold arbitrarily set on the Cl_int_ distribution in dataset 2 (**Model C**). Following class prediction by Model C, glucuronides are imputed a Cl_int_ value corresponding to the median Cl_int_ value of their class. Each of these three models was run under both descriptor selection strategies, yielding six model variants in total (hereafter denoted with the suffix -MSD or -GASD, e.g. Model A-MSD, Model A-GASD).

### 3.4. QSAR models performance and applicability domain

Classification models (Model A and Model C) were evaluated by balanced accuracy, sensitivity, specificity, and area under the ROC curve (AUC). Both Model B and Model C followed by class median imputation were evaluated by R² and mean absolute error (MAE), allowing direct comparison of the two strategies for Cl_int_ prediction. All metrics were computed under leave-one-out cross-validation (LOO-CV). Statistical significance was assessed by permutation testing (n = 1000) to validate GA-based feature selection and to assess performance for all six model variants. The applicability domain (AD) of each model was assessed individually using the descriptors retained for that specific model. A principal component analysis (PCA) was performed on the training set, and compounds were classified as within or outside the AD using a 5-nearest neighbour approach with a p95 distance threshold.

### 3.5. PBK model curation and reproduction

Twelve published human PBK models (representing thirteen parent chemicals) were selected to test the EHC parameterization tool. (Aichinger et al., 2023; Bigonne et al., 2025; Boonpawa et al., 2015; Boonpawa et al., 2017; Chen et al., 2024; Han et al., 2022; Martati et al., 2012; Notenboom et al., 2023; Punt et al., 2009; Stevanoska et al., 2025; Tao et al., 2022; Zhang et al., 2022) These were identified through a PubMed search combining the terms “PBK” and “glucuronide”. Selected models had to represent glucuronidation kinetics within a physiologically based or semi-mechanistic compartmental framework, report sufficient structural and parametric information for independent reproduction, allow evaluation against human in vivo data, and be implementable in freely accessible software (**Table S2**). The resulting set of models spans chemically diverse compounds, most of which had EHC discussed in the original publication and an original script available. Each model was independently reimplemented in Berkeley Madonna, Python, or R, and all scripts are publicly available at https://gitlab.ethz.ch/eth_toxlab/ehc-qsar-pbk. Code translation across software environments was assisted by Gemini (version 3.5). Model outputs were compared against the evaluation reported in the original publications, (Benedetti et al., 1977; Mathijssen et al., 2001; Mullen et al., 2006; Nunes et al., 2009; Oh et al., 2018; Sangster et al., 1987; Singh et al., 2022; Teeguarden et al., 2015; van Breemen et al., 2020; Weschler et al., 2015; Wong et al., 2022; Yuan et al., 2012) with one exception: for the deoxynivalenol model, (Notenboom et al., 2023) the original publication relied on a model-to-model comparison rather than human in vivo data, so evaluation was instead performed against independent in vivo pharmacokinetic data retrieved from the literature (**Table S3**). (Vidal et al., 2018) Models were retained for structure-based parameterization of EHC when reimplemented values fell within a factor of two of those predicted by the published model, or within the uncertainty range reported for that prediction.

### 3.6. Implementation and evaluation of structure-based EHC parameterization

The glucuronides represented across the selected PBK models were used as the application set for prediction of Cl_int_ (27 glucuronides) and substrate status (26 glucuronides, excluding SN-38-glucuronide due to its presence in dataset 1), and their inclusion within each QSAR model’s AD was evaluated. For glucuronides included in the AD of at least one Cl_int_ prediction model, structure-based EHC parameterization was integrated into the PBK model. Predicted Cl_int_ values were scaled to an in vivo hepatic context, yielding Cl_biliary_ (L/h), using hepatic MRP2 protein expression and liver weight following C. Y. Li et al. (2019). Structure-based EHC parameterization essentially relies on a biliary excretion flux leaving the hepatic compartment of the glucuronide toward a bile compartment. Biliary excretion flux was defined as the product of Cl_biliary_ and the hepatic free glucuronide concentration. The glucuronide in the bile is then entirely redirected, as the aglycone form, to the intestinal lumen compartment (the name of this compartment may vary depending on the structure of the initial PBK model). Indeed, the excreted glucuronide was assumed to undergo complete and instantaneous hydrolysis in the gut lumen. For PBK models lacking an aglycone intestinal compartment (hydroxy-safrole, hydroxy-estragole, and navtemadlin glucuronides), (Martati et al., 2012; Punt et al., 2009; Zhang et al., 2022) the deconjugated form was returned directly to the aglycone liver or central compartment, assuming complete intestinal wall absorption (a conservative assumption in the context of risk assessment). When fecal excretion was not represented in the initial PBK model, it was added using intestinal transit time as a first-order elimination rate (**Table S2**). (Y. T. Wang et al., 2015) In the PBK model for irinotecan, EHC was already parameterized with a flux governing bacterial deconjugation between the intestinal glucuronide and aglycone compartments, so only the biliary clearance value was substituted. (Tao et al., 2022) All other aspects of the PBK models, including any EHC of other chemicals (sulfates, parent chemicals), were replicated. The output of each PBK model was examined by comparing up to four parameterization scenarios: basal reproduction of the PBK model (representing possible reproduction challenges), null biliary excretion (Cl_biliary_ set to 0), Cl_biliary_ scaled from Model B prediction, and Cl_biliary_ scaled from median Cl_int_ imputation based on the Model C classification. Of note, for the PBK models which orginally did not include EHC, the first two scenarios are structurally identical. The outputs of these parameterization schemes were evaluated against human in vivo data **(Table S3)** and the predictions of the original publications. Scenario performance was assessed as the deviation between predicted and observed values, the best-performing scenario for a given endpoint being the one closest to the in vivo reference. For PBK models with a compartment equivalent to the intestinal lumen, and for which the glucuronide was identified as a potential MRP2 substrate, changes in aglycone concentration induced by structure-based EHC parameterization were compared to the aglycone’s intestinal permeability. Permeability values were taken from Caco-2 assays reported in the literature (Del Mar Contreras et al., 2016; Kaldas et al., 2003; Kamiya et al., 2020; Stevanoska et al., 2025), except for SN-38, for which no experimental value was available; its permeability was instead estimated using the QSAR model of Kamiya et al. (2020).

## 4. Results

### 4.1. MRP2 substrate status is clearly discriminated by structural descriptors

Systematic literature screening yielded 41 unique glucuronide chemicals with documented MRP2 transport activity or confirmed non-substrate status (**Figure 1**). The dataset is strongly dominated by steroid-related glucuronides (12/41), primarily testosterone and estrogen conjugates. Substrate and non-substrate classes already separated clearly along principal component 1 (PC1) of the chemical space PCA (**Figure 1A**), which captured more than 70% of dataset variance, indicating structural differentiation between the two classes. PC1 was driven almost equally by molecular weight, number of bonds, TPSA and hydrogen-bond donor count, and only marginally by LogP, which instead dominated PC2. Bile acid bisglucuronide and diglucuronide substrates, though included in dataset 1, were structurally distinct from the main substrate cluster. A subset of 18 MRP2 substrates with available Cl_int_ measurements constituted dataset 2. Measured Cl_int_ values spanned from 1 to 48 µL/min/mg protein (**Figure 1B**). A threshold of Cl_int_ = 20 µL/min/mg protein was applied to define low and high clearance classes, selected to ensure balanced class representation for Model C. Low and high clearance substrates overlapped in chemical space, with no clear separation along PC1 or PC2 (**Figure 1A**). Substrate status prediction toward MRP2 transport was performed by Model A, developed independently with MSD and GASD strategies (**Figure 2A-B**, **Table 1**). Both variants relied on logistic regression, retained four structural descriptors (both including MW), and achieved excellent LOO-CV performance, with the GASD-based model performing marginally better. Both variants were validated by permutation testing (p<0.01), as was the GASD feature selection procedure (p<0.001), confirming that model performance significantly exceeded chance.

**Fig. 1.**
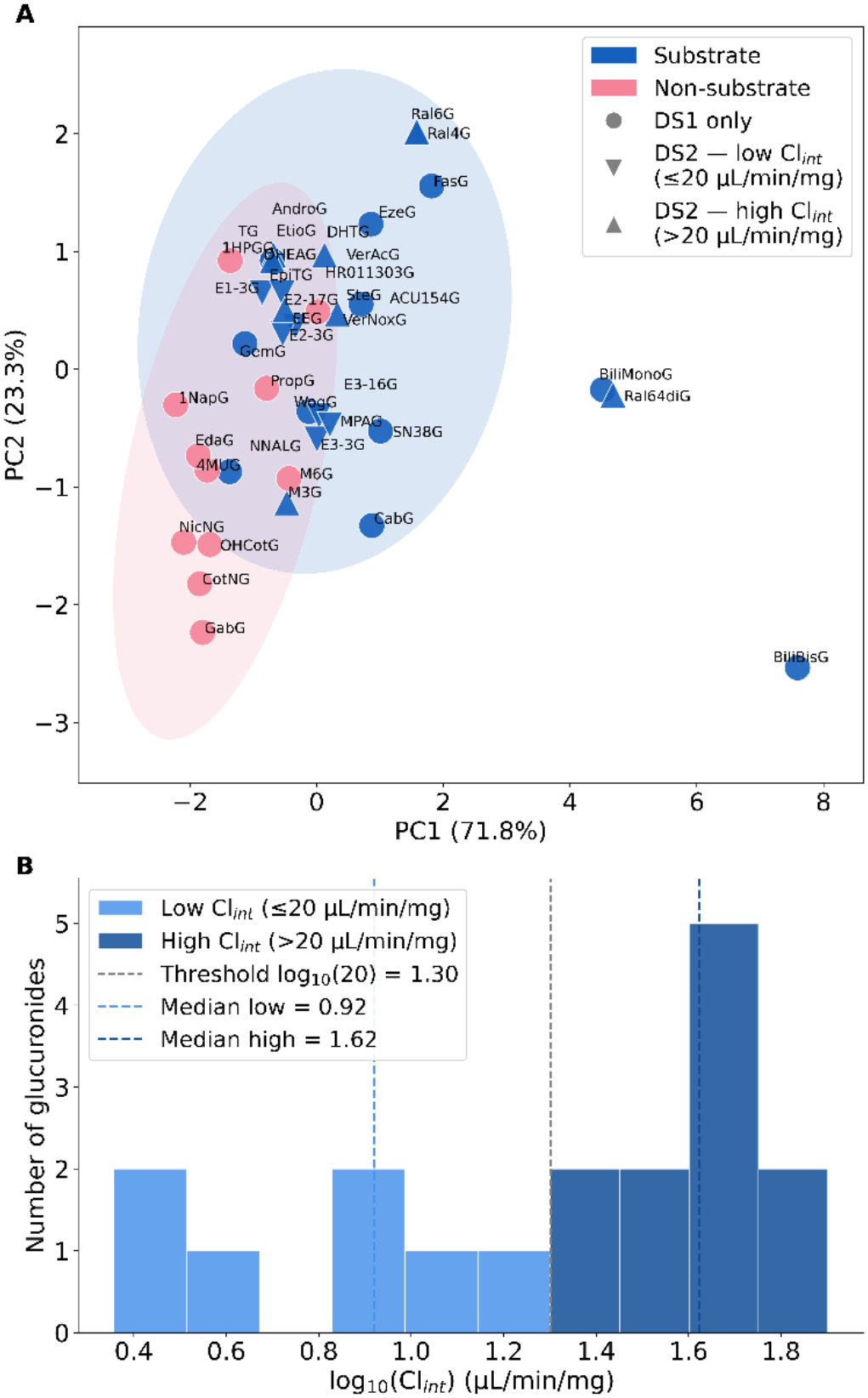
Overview of the MRP2 substrate classification dataset (dataset 1) and the intrinsic clearance regression dataset (dataset 2). **A.** PCA plot of the MRP2 glucuronide training dataset 1 (n=41) chemical space based on MSD (MW, LogP, TPSA, HBD, n_bonds). 95% confidence ellipses are shown for substrate and non-substrate groups, computed on monoglucuronides only. **B.** Distribution of intrinsic biliary clearance (Cl_int_) values in the dataset 2 (n=18), on a log10 scale. Dashed lines indicate the classification threshold and the class medians used for Cl_int_ imputation in Model C.

**Fig. 2.**
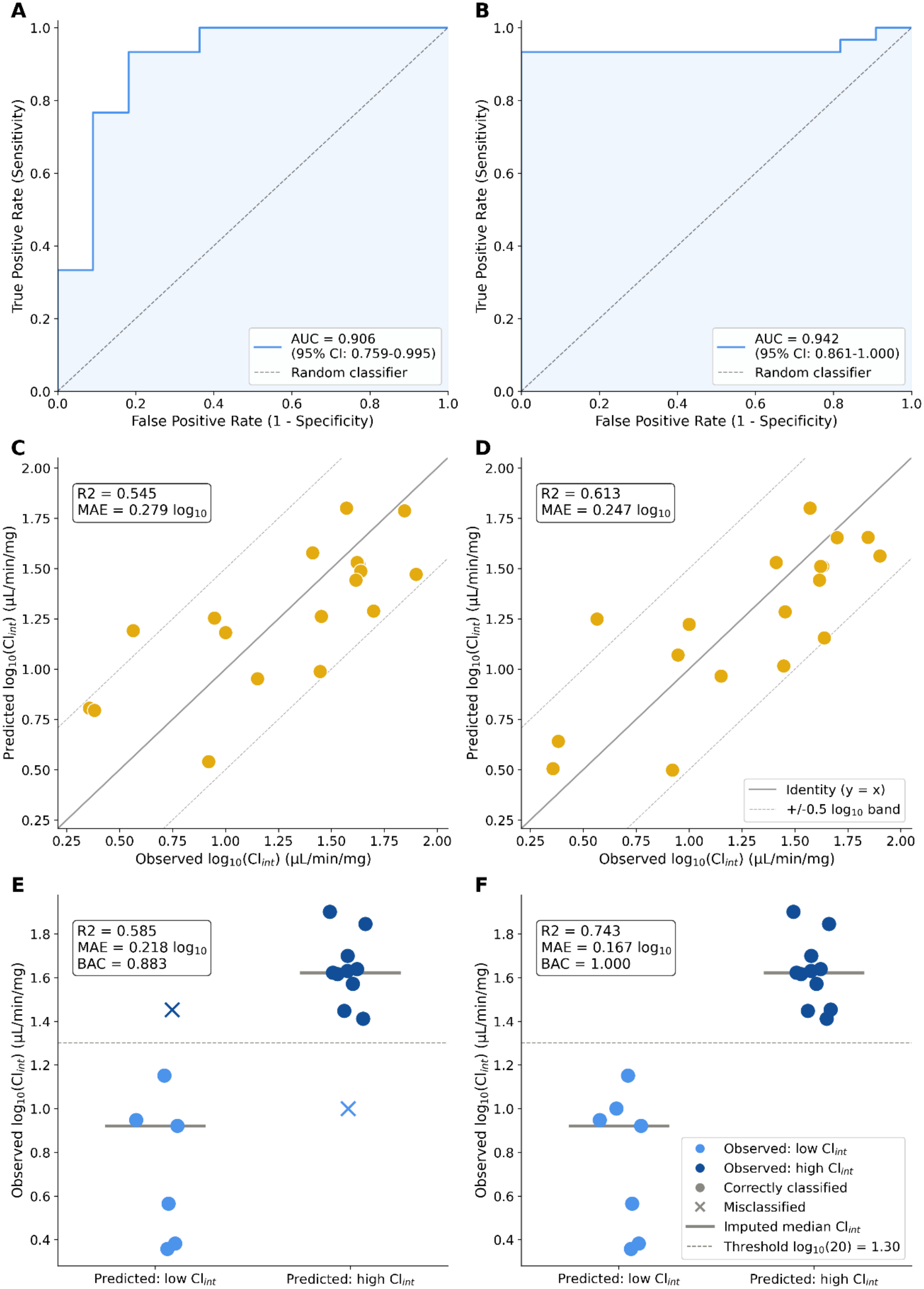
Performance of QSAR models. **(A, B)** ROC curves for the MRP2 substrate classification model (Model A) using the MSD and GASD variant, respectively, evaluated by LOO-CV (n=41). **(C, D)** Observed vs. predicted log_10_(Cl_int_) for the Cl_int_ regression model (Model B) using the MSD and GASD variant, respectively, evaluated by LOO-CV (n=18); dashed lines indicate ±0.5 log10 bounds. **(E, F)** Observed vs. class-predicted log_10_(Cl_int_) for the Cl_int_ classification model (Model C) with median imputation using the MSD and GASD variant, respectively, evaluated by LOO-CV (n=18); medians were not recalculated during LOO-CV. MSD: manually-based descriptor selection; GASD: genetic algorithm-based descriptor selection.

**TABLE 1:** Summary of QSAR models: descriptors, algorithms, and statistical validation.

|  | **MSD variants** |  |  | **GASD variants** |  |  |
|  | **Model A** | **Model B** | **Model C** | **Model A** | **Model B** | **Model C** |
|---|---|---|---|---|---|---|
| **Algorithm** | LogReg | SVR (RBF) | SVM_RBF + median | LogReg | SVR (RBF) | LogReg + median |
| **Features** | MW, LogP, TPSA, HBD | LogP, n_bonds | LogP, MW, n_bonds | MW, EState_VSA7, EState_VSA8, NumBridgeheadAtoms | PEOE_VSA6, LogP | Mordred_ATSC1Z, Mordred_ATSC7v |
| **BAC** | 0.878 | — | 0.889 | 0.967 | — | 1.000 |
| **AUC** | 0.906 | — | 0.948 | 0.942 | — | 1.000 |
| **R<sup>2</sup>** | — | 0.545 | 0.585 | — | 0.613 | 0.743 |
| **MAE (log10)** | — | 0.279 | 0.218 | — | 0.247 | 0.167 |
| **p model** | 0.001 | 0.007 | 0.003 | <0.001 | <0.001 | <0.001 |
| **p selection** | — | — | — | <0.001 | 0.141 | 0.010 |
| **AD coverage\*** | 73% | 67% | 67% | 92% | 37% | 22% |

***Table notes***: AD, applicability domain; AUC, area under the receiver operating characteristic curve; BAC, balanced accuracy; EState\_VSA7, EState\_VSA8, Electrotopological State Volume Surface Area descriptors (bins 7 and 8); GASD, genetic algorithm-based descriptor selection; HBD, hydrogen bond donors; LogP, octanol-water partition coefficient; LogReg, logistic regression; MAE, mean absolute error; Mordred\_ATSC1Z, Mordred\_ATSC7v, autocorrelation descriptors (Mordred package), based on atomic number (Z) and van der Waals volume (v) weighting, respectively; MSD, manually-based descriptor selection; MW, molecular weight; n\_bonds, total bond count; NumBridgeheadAtoms, number of bridgehead atoms; p model, p-value from model permutation testing; p selection, p-value from descriptor selection permutation testing; PEOE\_VSA6, Partial Equalization of Orbital Electronegativities Volume Surface Area descriptor (bin 6); R<sup>2</sup>, coefficient of determination; RBF, radial basis function (kernel); SVM\_RBF, support vector machine with RBF kernel; SVR, support vector regression; TPSA, topological polar surface area; —, not applicable; \*, of the application set.

### 4.2. Classification-based clearance outperforms direct continuous regression

Continuous Cl_int_ prediction was handled by Model B, a support vector regressor based on two descriptors and existing in two variants (**Figure 2C-D**, **Table 1**). Despite independent descriptor selection, both variants included logP. Their predictive performances were acceptable, with R² of 0.54 and 0.61, and RMSE of 0.32 and 0.29, for MSD and GASD respectively. Model C addressed the classification of DS2 chemicals into low and high clearance classes. Model C-MSDrely on a support vector machine with three descriptors; the GASD variant is based on logistic regression with two descriptors. Both achieved excellent classification performance (**Table 1**). All variants of Models B and C were validated by permutation testing, confirming that model performance significantly exceeded chance. The feature selection of Model C-GASD was similarly validated, unlike that of Model B-GASD (p=0.141). When Model C predictions were coupled with median Cl_int_ imputation and evaluated as a regression approach, performance exceeded that of Model B (**Figure 2E-F**), suggesting that binary Cl_int_ classification followed by class-median imputation is a more reliable approach than direct continuous Cl_int_ prediction for this dataset.

### 4.3. MSD models are more generalizable for Cl_int_ predictions

Twelve human PBK models were identified to be amenable to EHC parameterization. They spanned 13 chemically diverse parent chemicals, providing a stringent test of model generalizability (**Table 2**). Parent chemicals in this application dataset included environmental contaminants (bisphenol A, bisphenol S, diethyl phthalate), a mycotoxin (deoxynivalenol), food-relevant chemicals (polyphenols and phytoestrogens: genistein, isoxanthohumol, quercetin, resveratrol, and urolithin A; as well as the alkenylbenzenes estragole and safrole), and pharmaceuticals (irinotecan, navtemadlin). Together, these PBK models encompass 27 glucuronide metabolites targeted for EHC parameterization. Most are direct glucuronide conjugates of the parent chemical, while four are glucuronides of intermediate metabolites (8-prenylnaringenin glucuronide from isoxanthohumol (8PNG), monoethylphthalate glucuronide from diethyl phthalate (MEPG), and the 1-hydroxy glucuronides of estragole (EST1HG) and safrole (SAF1HG)). Seven are diglucuronides, all derived from quercetin (QUR33’diG, QUR34’diG, QUR37diG, QUR3’7diG, QUR3’4’diG, QUR4’7diG) and genistein (GEN4’7diG).

**Table 2:** Predicted MRP2 transport properties of the application dataset.

| **Parent chemical** | **Metabolite (abbreviation)** | **Substrate status** |  | **Cl<sub>biliary</sub> (L/h)** | **Cl<sub>int</sub> class** |
|  |  | **Model A MSD** | **Model A GASD** | **Model B MSD** | **Model C MSD** |
|---|---|---|---|---|---|
| Bisphenol A | Bisphenol A glucuronide (BPAG) | Non substrate | Non substrate | 0.82 | Low |
| Bisphenol S | Bisphenol S glucuronide (BPSG) | Non substrate | Non substrate | 1.06 | Low |
| Deoxynivalenol | Deoxynivalenol glucuronides (DONG : DON3G, DON15G) | Non substrate | NA* | NA* | NA* |
| Estragol | 1-hydroxyestragol-glucuronide (EST1HG) | Non substrate | Non substrate | 1.76 | High |
| Genistein | Genistein monoglucuronides (GENG: GEN4’G, GEN7G) | Substrate | Substrate | 0.49 | Low |
|  | Genistein-4’,7-diglucuronide (GEN4’7diG) | NA* | Substrate | NA* | NA* |
| Isoxanthohumol | Isoxanthohumol glucuronide (IXNG) | Substrate | Substrate | 8.05 | High |
|  | 8-prenylnaringenin glucuronide (8PNG) | Substrate | Substrate | 5.40 | High |
| Diethyl phthalate | Monoethylphthalate glucuronide (MEPG) | Non substrate | Non substrate | 2.59 | High |
| Navtemadlin | Navtemadlin glucuronide (NAVG) | Substrate | Substrate | 5.73 | High |
| Quercetin | Quercetin monoglucuronides (QURG: QUR3G, QUR7G, QUR3’G, QUR4’G) | Substrate | Substrate | 0.84 | Low |
|  | Quercetin diglucuronides (QUR3,3’diG, QUR3,4’diG, QUR3,7diG, QUR3’,7diG, QUR3’,4’diG, QUR4’,7 diG) | NA* | Substrate | NA* | NA* |
| Resveratrol | Resveratrol monoglucuronides (RESG: RES3G, RES4G) | Substrate | Non substrate | 0.62 | Low |
| Safrole | 1-hydroxysafrole glucuronide (SAF1HG) | Non substrate | Non substrate | 1.82 | High |
| Irinotecan | SN-38 glucuronide (SN38G) | NA** | NA** | 2.33 | High |
| Urolithin A | Urolithin A glucuronide (UAG) | Non substrate | Non substrate | 3.10 | High |

***Table notes***: \*, out of applicability domain; \*\*, excluded of the analysis because included in the training set (dataset 1). MSD: manually-based descriptor selection; GASD: genetic algorithm-based descriptor selection.

Against the diverse chemical background, AD coverage of the six QSAR model variants varied substantially (**Table 1, Table S4**, **Figure 3**). Model A-GASD covered a larger proportion of the application dataset than Model A-MSD (92% and 73%, respectively), but for Models B and C the pattern reversed: the MSD strategy retained substantially more chemicals within its AD domain than GASD. Models B and C-MSD maintained reasonable coverage (67%), whereas the GASD-based models declined sharply, with Model C-GASD applicable to only 7 of 27 chemicals. Diglucuronides were the most consistently excluded chemicals across ADs, rejected by all models except Model A-GASD. Since diglucuronide conjugates fell outside the AD of models B and C, precluding reliable clearance prediction, they were not further considered for structure-based EHC parameterization in PBK models. Deoxynivalenol glucuronides were also frequently excluded (4 QSAR model variants out of 6). As they were predicted as non-substrates by Model A-MSD (within AD), they were nonetheless retained for structure-based EHC parameterization in PBK models as a deliberate negative control, to assess the internal consistency of the method. Given their broader AD coverage and greater generalizability, only Cl_int_ predictions derived from the MSD model variants were carried forward for PBK model parameterization.

**Fig. 3.**
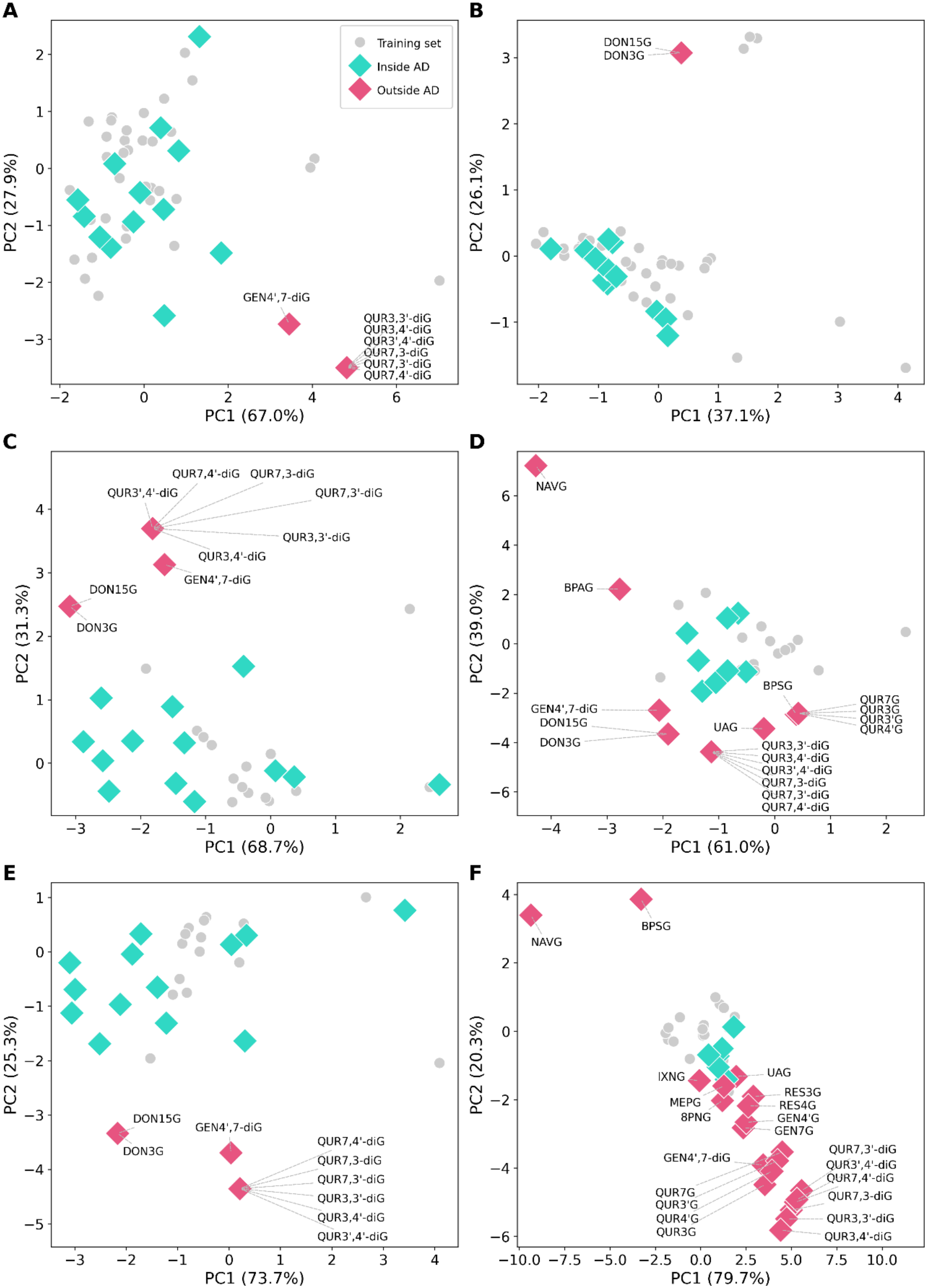
Applicability domains (AD). PCA of the application set projected onto the chemical space of the training sets, with ADs assessed by the 5-nearest neighbours method (p95 threshold); out-of-AD chemicals are labelled. **(A, B)** MRP2 substrate classification training set (dataset 1, n=41) using MSD and GASD, respectively; 7 and 2 chemicals out of AD (application set n=26). **(C, D)** MRP2 Cl_int_ regression training set (dataset 2, n=18) using MSD and GASD, respectively; 9 and 17 chemicals out of AD (application set n=27). **(E, F)** MRP2 Cl_int_ classification training set (dataset 2, n=18) using MSD and GASD, respectively; 9 and 21 chemicals out of AD (application set n=27). MSD: manually-based descriptor selection; GASD: genetic algorithm-based descriptor selection.

### 4.4. Application set spans diverse predictions of MRP2 substrate status and Cl_int_

The application set comprised 20 monoglucuronides which were further considered for structure-based EHC parameterization. Ten of these were glucuronide positional isomers, spanning four chemical groups: deoxynivalenol glucuronides (DONG), genistein glucuronides (GENG), quercetin glucuronides (QURG), and resveratrol glucuronides (RESG). Within each group, QSAR models were unable to discriminate between positional isomers (**Table 2**, **Figure 3**). Summarizing these isomers by group for the remainder of the analysis yielded 14 monoglucuronides. Among them, SN38G was already identified as a substrate of MRP2 (Chu et al., 1998); as it is part of the training set, it was excluded from Model A predictions. Twelve of the remaining 13 glucuronides fell within the AD of both Model A variants, and 11 of these 12 reached consensus on substrate status classification (**Table 2**): six glucuronides were unanimously identified as non-substrates and five as substrates (**Figure 4A**). RESG did not reach consensus, with an average substrate probability of 0.44, while BPSG, although classified as a non-substrate by both model variants, had an average substrate probability of 0.46; both chemicals therefore were ambiguous with respect to substrate status. No link was observed between predicted substrate status and prior EHC modeling in the original PBK models. The range of Cl_biliary_ scaled from Model B predictions of the application set ranged from 0.49 L/h to 8.05 L/h (**Table 2**). The application set included both low- and high-clearance classes predicted by Model C, corresponding to Cl_biliary_ values of 1.05 L/h and 5.30 L/h, respectively. Models B and C broadly converged in application set predictions: glucuronides assigned to the high-clearance class by Model C were systematically associated with Cl_biliary_ predictions above 1.06 L/h by Model B, while glucuronides assigned to the low-clearance class by Model C were systematically associated with Cl_biliary_ predictions ≤1.06 L/h by Model B.

**Fig. 4.**
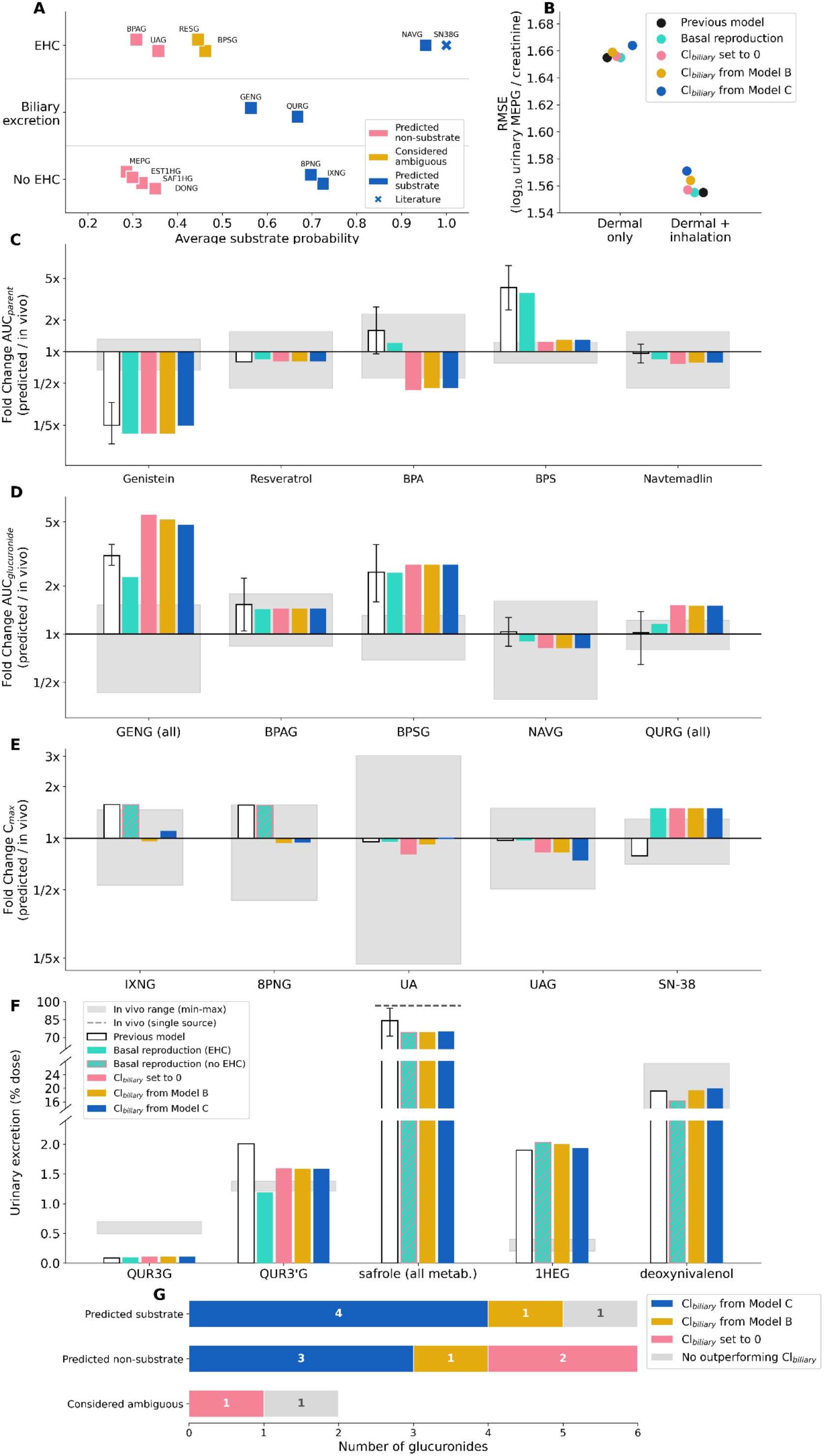
Evaluation of PBK models with structure-based EHC parameterization. **(A)** Predicted substrate probability by prior EHC representation in the original PBK models; SN38G plotted at probability = 1 by convention (literature-confirmed substrate). **(B)** Root mean square error (RMSE) of log₁₀-transformed urinary MEP-glucuronide/creatinine predictions (hood and no-hood exposure conditions). **(C, D)** Fold change in predicted plasma AUC relative to in vivo values for the aglycone and glucuronide metabolite, respectively (log₂ scale). **(E)** Fold change in predicted plasma Cmax relative to in vivo values (linear scale). **(F)** Predicted urinary excretion (% dose). **(G)** Best-performing Cl_biliary_ scenario per glucuronide in the application set, grouped by predicted MRP2 substrate status (**Table S5**). Evaluation scenarios are provided in **Table S3**.

### 4.5. Structure-based EHC parameterization yields acceptable PBK model performance

PBK models associated with the application set were reproduced and newly implemented, now with structure-based EHC parameterization. Model outputs were then evaluated against available human in vivo data. Endpoints included aglycone and metabolite AUC, C_max_, percentage excreted in urine, and log-transformed urinary glucuronide-to-creatinine ratios (**Figure 4B–F**). Structure-based EHC parameterization comprised three scenarios: Cl_biliary_ set to 0, set to the scaled Model B prediction, and set to the scaled Model C prediction with median-class imputed Cl_int_ (the latter two hereafter referred to as non-null Cl_biliary_ scenarios). Each scenario was also compared to the original published model and to its basal reproduction. Reproduced predictions fell within 2-fold of the published values for all comparisons (median 1.11-fold). The largest deviation was for the irinotecan metabolite SN38 (1.9-fold on C_max_), where reproducibility rather than EHC parameterization accounted for most of the difference from the original model (**Figure 4D**).

We expected null Cl_biliary_ to best represent predicted non-substrates, and the Model C Cl_biliary_ prediction to best represent predicted substrates and ambiguous compounds. Under this a priori assignment, structure-based EHC parameterization yielded predictions within 5-fold of in vivo values for all 15 AUC and C_max_ datapoints, within 2-fold for 11/15 (73%), and within the in vivo variability range for 8/15 (53%) (**Figure 4C–E**). Isoxanthohumol and 8-PN glucuronides (IXNG, 8PNG) gave the clearest support for this assignment: non-null Cl_biliary_ scenarios markedly outperformed the null scenario for both, consistent with their predicted MRP2 substrate status (**Figure 4E**).

To identify which Cl_biliary_ scenario performed best for each glucuronide overall, and whether this aligned with predicted MRP2 substrate status, we compared scenario-level performance across all endpoints and application-set compounds (**Figure 4G**; **Table S5**). Performance here means proximity to the in vivo reference, assessed across each molecule’s informative endpoints. Non-null Cl_biliary_ scenarios outperformed the null scenario for the majority of glucuronides regardless of predicted substrate status: the Model C scenario performed best for 4/6 predicted substrates and 3/6 predicted non-substrates (**Figure 4G**). This indicates that structure-based Cl_biliary_ parameterization, when available, generally improved predictions even for compounds not predicted to be MRP2 substrates. Two cases departed from this pattern in informative ways. Diethyl phthalate (MEPG) offered the clearest support for the null-Cl_biliary_ expectation, with the null scenario outperforming both non-null scenarios (**Figure 4B**). For urolithin A (UA), the null scenario performed worst for aglycone C_max_ but best among the three scenarios for glucuronide AUC (**Figure 4E**), so neither endpoint alone supported classifying UA glucuronide as a non-substrate. For bisphenol S (BPS), considered ambiguous for MRP2 substrate status, the null Cl_biliary_ scenario yielded the closest parent-compound AUC prediction, while null and non-null scenarios performed similarly for the glucuronide AUC (**Figure 4C,D**). All three structure-based scenarios fell within the in vivo variability range for the glucuronide, and markedly improved predictions of the parent compound relative to the original model. Predicted Cl_biliary_ values from Model B and Model C were numerically close throughout, but Model C was the best-performing scenario more often (**Figure 4G**), suggesting a modest but consistent advantage for the Model C strategy. Taken together, these results indicate that structure-based EHC parameterization yields PBK model predictions comparable to data-fitted implementations, while offering clear advantages in terms of mechanistic grounding and independence from in vivo calibration data.

### 4.6. Structure-based parameterization reveals the contribution of EHC to intestinal aglycone exposure

Having established that structure-based EHC parameterization yields PBK model predictions consistent with measured in vivo values, we next examined its effect on predicted gut lumen concentrations. Structure-based EHC parameterization was applied to seven glucuronides predicted as MRP2 substrates or classified as ambiguous, plus one substrate previously identified in the literature (SN38G). To evaluate the resulting change in predicted gut lumen exposure, intestinal lumen concentrations of the deconjugated aglycone were predicted over 24 h. Predictions were compared between a null-Cl_biliary_ scenario and the Cl_biliary_ prediction based on Model C, using terminal (C_24h_) and cumulative (AUC_8–24h_) exposure ratios as metrics, in the intestinal lumen compartment (name variable between original models) (**Fig. 5A–G**). The magnitude of this contribution varied widely across chemicals, though most had a higher predicted terminal concentration with EHC parameterization. For genistein and quercetin, EHC parameterization markedly increased intestinal lumen concentrations relative to null Cl_biliary_, indicating that biliary excretion is a major contributor to gut exposure for these two polyphenols. A C_24h_ ratio could not be computed for genistein, as intestinal lumen concentrations under null Clbiliary collapsed to a numerical near-zero after approximately 4 h due to fast absorption, making the resulting ratio unquantifiable (**Fig. 5A**); quercetin reached C24h and AUC8–24h ratios of 6580-fold and 1590-fold, respectively (**Fig. 5B**). SN38, isoxanthohumol, and 8-prenylnaringenin displayed a smaller biliary excretion contribution, with C_24h_ ratios ranging from 3.12- to 18.0-fold, but comparatively lower AUC_8–24h_ ratios (1.01- to 2.86-fold) (**Fig. 5C–E**). For bisphenol S and resveratrol, both considered ambiguous toward MRP2 substrate status, EHC contributed little to intestinal lumen concentration, with both ratios close to unity (**Fig. 5F–G**). Navtemadlin could not be included, as the initial PBK model routed biliary excretion directly from the gallbladder to the central compartment, lacking a compartment equivalent to the intestinal lumen. Quantifiable C_24h_ ratios were inversely related to the aglycone’s Caco-2 permeability (**Fig. 5H**, Spearman’s ρ = -0.94, p = 0.005, n = 6): quercetin, with the lowest apparent permeability coefficient, reached the largest predicted difference in intestinal lumen concentration between the null-Cl_biliary_ and Cl_biliary_ from Model C scenarios, while bisphenol S, with the highest permeability, reached almost no difference between scenarios. No visible link was observed between C_24h_ ratio and the Cl_int_ class assigned by Model C (**Fig. 5H**). Among chemicals with appreciable Cl_biliary_, this suggests that intestinal permeability, rather than the magnitude of Cl_biliary_ itself, is the main driver of the observed differences in intestinal lumen concentration.

**Fig. 5.**
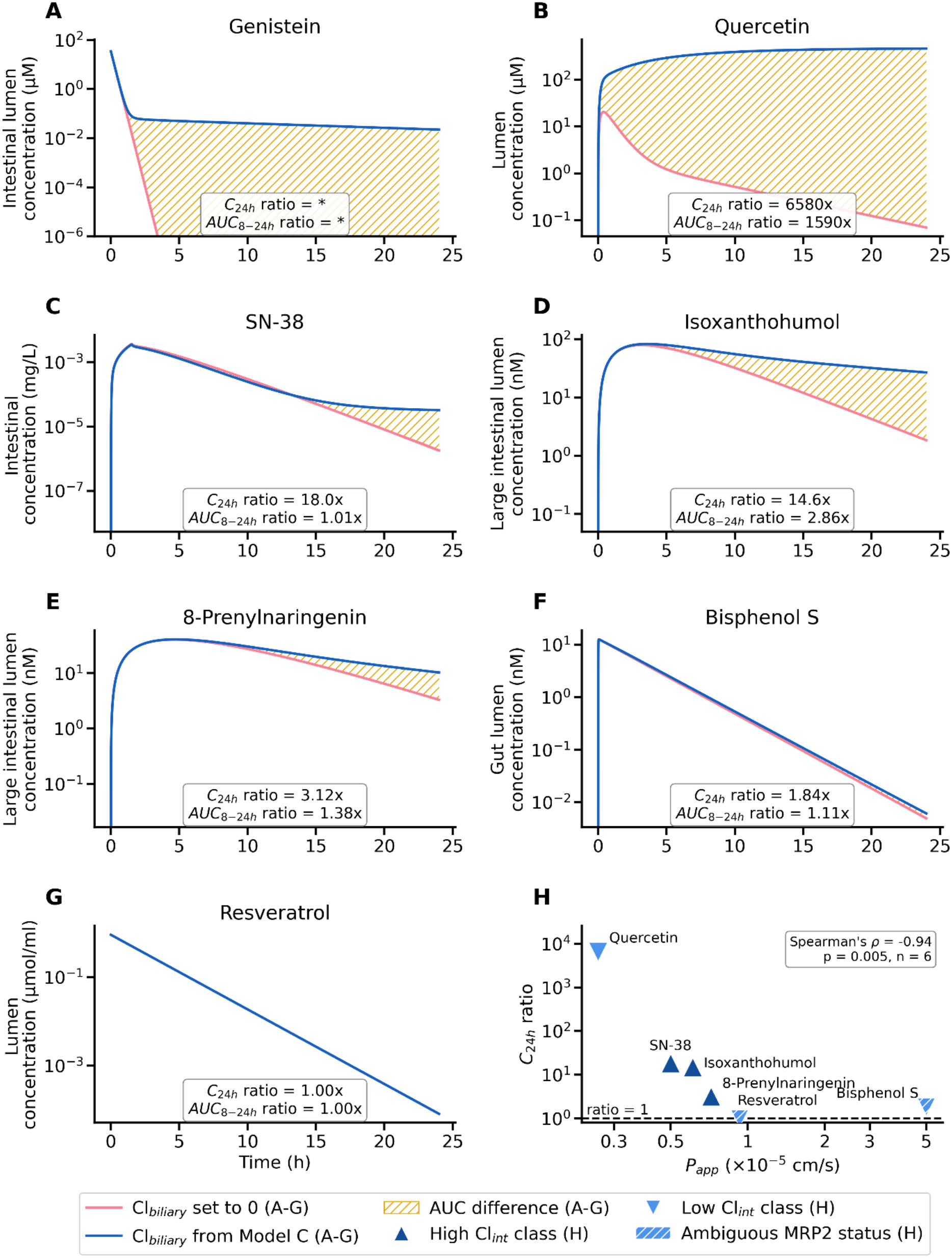
Contribution of EHC to predicted intestinal lumen concentration of aglycones. (A–G) Intestinal lumen concentration of the deconjugated aglycone over 24 h, comparing a scenario without EHC (Cl_biliary_ set to 0, pink) against structure-based EHC parameterization (Cl_biliary_ based on Model C, blue). The seven aglycones here correspond to glucuronides predicted as MRP2 substrates, considered ambiguous or previously identified by literature, whose PBK models include an intestinal or gut lumen compartment. C_24h_ and AUC_8–24h_ ratios are indicated for each aglycone; * indicates a non-quantifiable ratio. (H) Relationship between aglycone passive permeability (P_app_, literature (Del Mar Contreras et al., 2016; Kaldas et al., 2003; Kamiya et al., 2020; Stevanoska et al., 2025) or QSAR-derived for SN38 (Kamiya et al., 2020)) and C_24h_ ratio (log scale) for the six aglycones with a quantifiable ratio, with the corresponding Spearman correlation. Marker orientation indicates the Cl_int_ class assigned by Model C (upward triangle, high; downward triangle, low); hatched markers indicate associated glucuronides with an MRP2 substrate status considered ambiguous.

## 5. Discussion

In this study, we developed and evaluated a mechanistic, structure-based tool for parameterizing EHC of glucuronides in human PBK models. It discriminates glucuronide substrate status for the biliary excretion transporter MRP2, and predicts MRP2-mediated Cl_int_ through either continuous regression or low/high Cl_int_ classification. Manual and genetic algorithm-based descriptor selection strategies both yielded good to excellent predictive performance for the training set under LOO-CV. An application set of glucuronides from 13 published PBK models was then used to compare the generalizability of the two strategies, with manually selected descriptors generalizing better for Cl_int_ prediction. Integrating structure-based EHC parameterization into these PBK models yielded close agreement with in vivo data and revealed a predictable contribution of EHC to intestinal aglycone exposure.

Despite the limited training dataset, applicability and reusability were priorities in design of this prediction tool. QSAR models were built on a dataset deliberately restricted to human MRP2-mediated glucuronide transport (41 chemicals for substrate classification, 18 for Cl_int_ prediction). The resulting limitations in statistical power and overfitting risk led us to use simple learning algorithms, namely LOO-CV as the validation strategy, and permutation testing across models and feature selection procedures. Neither of the two identified prior approaches motivating this transporter- and substrate-specific focus were robust or generalizable: The model by Yang et al. (2009) performed poorly on external test sets (Sharifi & Ghafourian, 2014) and the model by Varma et al. (2012) failed to establish an acceptable quantitative relationship between chemical structure and biliary clearance. To critically evaluate the generalizability of our QSAR models, we curated an application dataset comprised of glucuronides drawn from published PBK models, corresponding to the intended use case. To challenge the QSAR models’ applicability domain limitations, particular attention was paid to the chemical diversity of this dataset. We observed excellent AD coverage for the substrate classification models. For example, for the Cl_int_ prediction models with MSD strategy, only deoxynivalenol glucuronides and diglucuronides were excluded. These exclusions were expected since both deoxynivalenol glucuronides and diglucuronides were structurally separated from the rest of the training set (**Figure 1A)**, despite inclusion of diglucuronides in datasets 1 and 2. Given that the application set was assembled independently of model development, its coverage is reasonable and, together with the excluded chemicals, clearly delineates the boundaries within which the framework currently can be applied. We also observed that the QSAR models presented here were unable to discriminate positional isomers, which is consistent with Dataset 2 containing three pairs of positional isomers with identical Cl_int_ class assignment (estradiol-17-glucuronide and estradiol-3-glucuronide; estriol-3-glucuronide and estriol-16-glucuronide; raloxifene-4’-glucuronide and raloxifene-6-glucuronide). Dataset 1 contained both morphine-3-glucuronide (substrate) and morphine-6-glucuronide (non-substrate), which alone proved insufficient to enable position-sensitive classification. While gathering more training data might expand the chemical space coverage and discriminatory precision of the models, at present, they perform well and generalize reasonably well across monoglucuronides relevant to kinetically model with EHC. For that purpose, we recommend using the MSD model variants, as their descriptors are widely available in standard cheminformatics toolkits, facilitating reuse by PBK modelers. For Cl_int_ prediction, we recommend Model C with class-median imputation over Model B, for both performance (**Figure 4G**) and interpretability. Model C maps directly onto two biologically meaningful biliary clearance schemes, and generates two simulation scenarios without requiring a continuous prediction. Both QSAR models are implemented in a publicly available Python script (https://gitlab.ethz.ch/eth_toxlab/ehc-qsar-pbk), which takes a SMILES string as input and returns the predicted MRP2 substrate status, Cl_int_ and Cl_biliary_.

Another takeaway from the present work concerns the chemical determinants underlying biliary excretion of glucuronides. The dual descriptor strategy allowed selection from both commonly used physicochemical properties (MSD) and broader structural descriptors, from which the genetic algorithm could identify combinations maximizing predictive performance (GASD). Of note, these independent strategies converged on common descriptors: MW in both variants of Model A, and LogP in both variants of Model B (**Table 1**). This consistency is in line with the established mechanistic relevance of MW for biliary excretion and the empirical threshold of 300 Da above which metabolites are expected to undergo biliary excretion (McLeod & He, 2020). Likewise, LogP influences membrane partitioning, relevant to transporter-substrate interaction. LogP was similarly connected to biliary excretion by Varma et al. (2012). The remaining MSD descriptors mostly align with previous literature: TPSA and HBD correspond to polar surface area and HBD descriptors, and GASD descriptors, while less directly interpretable, remain biologically plausible and similarly echo prior findings (Varma et al, 2012). EState_VSA7/8 and PEOE_VSA6 relate to electronic and steric surface properties previously linked to biliary excretion (Yang et al., 2009). ATSC1Z/ATSC7v encode atomic and volumetric autocorrelation, capturing where heavy atoms and molecular volume are distributed along the glucuronide scaffold. This is consistent with recent structural evidence that MRP2’s binding pocket is permissive rather than shape-restrictive, accommodating ligands primarily based on their overall shape and volume distribution (Ishimoto et al., 2026).

Beyond confidence in the selected descriptors, predicted Cl_biliary_ values also align with experimentally measured human in vivo biliary clearance values available in the literature Ghibellini et al. (2006) observed human biliary clearance spans approximately 0.06 to 7.4 L/h, which is corresponding to the low and high class Cl_biliary_ values used here (1.05 and 5.30 L/h). The range predicted by our Model B (0.5–8 L/h) is similarly close (**Table 2**). This agreement likely reflects the stringency of the inclusion criteria for dataset 2, limited to consistent assay format (ATP-dependant transport in inside-out Sf9 vesicles), a well-controlled in vitro system that limits confounding from other transporters or passive diffusion processes present in more complex systems. It may also reflect the mechanistic coherence of the in vivo scaling approach used here (C. Y. Li et al., 2019). These Cl_biliary_ predictions were implemented as a structure-based parameterization of EHC across 13 independent PBK models, which yielded generally strong predictions across parent and glucuronide endpoints. All AUC and C_max_ predictions were within 5-fold of observations and 73% were within 2-fold, a level of accuracy similar to or exceeding that reported for fully in silico/in vitro-parameterized PBK models (Punt et al., 2022), and further supporting the biological plausibility of this parameterization (**Figure 4**). Urolithin A offers a particularly informative case: although its glucuronide was predicted as an MRP2 non-substrate, PBK model performance consistently improved under non-null Cl_biliary_. This discrepancy could be explained by the known transport of urolithin A and its glucuronide by BCRP (Breast Cancer Resistance Protein), another major canalicular efflux transporter not represented in the present model (González-Sarrías et al., 2013). This result illustrates the internal coherence of the present tool: where MRP2 substrate prediction and PBK model performance diverge, the divergence points to a biologically identifiable alternative pathway. Broader transporter coverage therefore would be a natural next step for future research, however the scarcity of data on BCRP-mediated glucuronide transport remains a considerable obstacle for QSAR development. Overall, the present MRP2-centered framework is expected to capture the dominant pathway for most of the glucuronides considered here (Järvinen et al., 2020). An aspect not addressed by the current implementation is the timing of biliary release itself, which depends on gallbladder emptying and is largely driven by meal intake. (Folz et al., 2021) Given the diversity of administration routes and chemical classes represented in the application set, this timing aspect was not modeled here, and biliary content release was instead assumed to occur continuously alongside hepatic clearance.

The present structure-based EHC parameterization tool addresses methodological gaps that limit the accuracy of internal concentration predictions in PBK models. Under chronic exposure, EHC increases long-term internal concentrations, and hence accumulation potential, relative to chemicals not undergoing EHC. This phenomenon is particularly important to quantify for chemicals undergoing glucuronidation, with intestinal deglucuronidation directly impacting the kinetics of the aglycone. Efforts to model EHC in PBK models have so far relied on calibration against human or animal in vivo data, creating a substantial risk of overfitting and dependence on scarce in vivo measurements. The case of isoxanthohumol illustrates the added value of this framework for PBK model accuracy. Its intermediate metabolite, 8-prenylnaringenin, is also administered orally in the evaluation dataset, and structure-based EHC parameterization markedly improved C_max_ prediction for both chemicals (**Figure 4**). This is precisely the use case this framework is intended to support: enabling PBK modelers to incorporate a mechanistically grounded EHC module using structure alone. Another consequential improvement concerns predicted intestinal lumen concentrations, necessary to predict gut microbial biotransformations.

Beyond deglucuronidation, the gut microbiota is capable of performing a wide range of metabolic transformations, some of which may impact host health via the formation of bioactive metabolites. (Koppel et al., 2017; Zimmermann et al., 2019) Effectively integrating these microbiota-driven biotransformations into PBK models (Stevanoska et al., 2026; Stevanoska et al., 2024) relies on accurate intestinal concentration values, which can be strongly impacted by biliary excretion and EHC. Therefore, predicting microbial metabolite biokinetics depends on the quality of EHC parameterization. For glucuronides identified as potential MRP2 substrates, comparing the null-Cl_biliary_ and Model C-predicted Cl_biliary_ scenarios revealed the contribution of EHC to intestinal aglycone concentrations can be substantial (**Figure 5**). C_24h_ ratios ranged from 1.00-fold (resveratrol) to 6580-fold (quercetin), with a 1590-fold difference in quercetin AUC over the elimination phase between the two scenarios. This is consistent with observations in Mrp2-deficient (TR⁻) rats, where intestinal lumenal secretion of a the structurally related ethinylestradiol glucuronide was reduced by half relative to wild type (Zamek-Gliszczynski et al., 2011). The range across chemicals was consistent with the passive permeability of the aglycone itself, rather than with the underlying Cl_biliary_ value, with Caco-2 permeability inversely correlated with C_24h_ ratio across the available datapoints (**Fig. 5H**; Spearman’s ρ = -0.94, p = 0.005, n = 6), though this correlation should be interpreted with caution given the small number of chemicals. This pattern, though intuitive, is recovered by the PBK simulations and indicates that the extent to which EHC increases local intestinal exposure depends on glucuronide biliary excretion and aglycone reabsorbtion rates. The sustained, low-permeability-driven intestinal aglycone concentrations predicted here, notably for quercetin and isoxanthohumol, could have a substantial impact on microbiome metabolism and associated health impacts. Overall, these results position structure-based EHC parameterization as a foundation for microbiome-competent PBK models capable of linking predicted lumen concentrations to microbial biotransformation and host-microbiome interactions. More broadly, this framework demonstrates how structure-based prediction can close persistent data gaps in PBK modeling, offering a scalable route toward animal-free, mechanistically grounded human exposure assessment.

## Acknowledgements

The European Partnership for the Assessment of Risks from Chemicals has received funding from the European Union’s Horizon Europe research and innovation program under Grant Agreement No 101057014 and has received co-funding of the authors’ institutions. Views and opinions expressed are, however, those of the author(s) only and do not necessarily reflect those of the European Union or the Health and Digital Executive Agency. Neither the European Union nor the granting authority can be held responsible for them.

